# Comparative Metagenomic Analysis of *Chondrosia* and *Chondrilla* Sponge Microbiomes Reveals Distinct Symbiotic Communities, Functional Potential, and Contrasting Environmental Responses

**DOI:** 10.64898/2026.11.25.768430

**Authors:** Sofia Almodovar, Joseph Ryan, Kaden Ramirez, Linda K. Loving, Camille Leal

## Abstract

Marine sponges frequently maintain distinct, host-specific microbial communities despite inhabiting overlapping or identical environments. In this study, we performed comparative shotgun metagenomic sequencing on two sympatric sponge taxa, *Chondrilla* and *Chondrosia*, collected from the same shallow-water habitat in the Florida Keys to examine whether differences in microbiome composition and functional potential persist under shared environmental conditions. Morphological examination and phylogenetic analyses of nuclear 18S rRNA sequences confirmed the taxonomic placement of the green specimens within *Chondrilla* and the black specimens within *Chondrosia sp*. Community-level profiling revealed taxonomic differences between the two hosts: the *Chondrilla* microbiome exhibited a strong enrichment of Cyanobacteriota, notably *Candidatus* Synechococcus spongiarum, whereas the *Chondrosia* microbiome was characterized by Poribacteria, Chloroflexota, Nitrosopumilales, and other sponge-associated lineages. Functional annotation of metagenome-assembled genomes (MAGs) identified distinct functional potential between the two microbiomes, particularly regarding pathways associated with osmoregulation, oxidative and environmental stress responses, and secondary-metabolite biosynthesis, including diverse biosynthetic gene clusters (BGCs) such as terpenes and RiPPs. Additionally, parallel physiological monitoring during a freshwater exposure experiment demonstrated contrasting environmental responses, with *Chondrosia* exhibiting long-term survival over ten months under static low-salinity conditions compared to rapid deterioration in *Chondrilla*. Together, our findings provide genome-resolved evidence that sympatric sponge hosts maintain distinct microbial assemblages and functional profiles, establishing a framework for future investigations linking sponge-microbe interactions, biosynthetic potential, and stress resilience.

## 1. Introduction

### 1.1 Marine sponges and their associated microbiomes

Marine sponges (Porifera) inhabit a broad range of marine environments and maintain complex associations with microorganisms, including bacteria, archaea, and photosynthetic microorganisms. These microbial communities can contribute substantially to sponge metabolism and physiology through processes such as carbon fixation, nitrogen cycling, nutrient transformation, and the production of metabolites that influence host defense and ecological interactions [1–8]. The sponge host, in turn, provides microorganisms with a structured environment and access to host-derived resources, creating an integrated biological system commonly known as the sponge holobiont [1,6,8].

Sponge-associated microbial communities represent some of the most diverse microbial assemblages known from marine animals. Early studies established that microorganisms consistently inhabit sponge tissues but remain absent or uncommon in surrounding seawater, leading researchers to propose the concept of a sponge-specific microbiota [1,4]. Culture-independent studies have demonstrated that sponge microbiomes contain both broadly distributed microbial taxa and host-associated microbial lineages, with different sponge species frequently harboring distinct microbial communities [9–11].

Importantly, host specificity can persist even when sponge species inhabit geographically close or environmentally similar habitats. Comparative studies have demonstrated that host identity can explain substantial variation in microbial community composition, whereas environmental conditions may explain comparatively less variation [10,11]. For example, Easson and Thacker [12] found strong effects of host identity and host phylogeny on microbiome structure across tropical sponges collected over a relatively narrow geographic range. Similarly, Reveillaud et al. [13] demonstrated host-specific bacterial associations across substantial geographic and bathymetric gradients, indicating that local environmental conditions alone cannot explain microbial community structure. Schmitt et al. [14] also identified core, variable, and species-specific bacterial communities across multiple sponge taxa.

This host-associated organization holds particular relevance for sympatric sponge species. Caribbean reefs and shallow marine environments support diverse sponge assemblages in which multiple sponge species may occur in close proximity while maintaining distinct microbial communities. Freeman et al. [15], for example, found that host identity accounted for a large proportion of variation in microbial community structure among sympatric Caribbean sponge species collected at the same sites. More recently, Mazzella et al. [16] demonstrated substantial microbiome diversification among coexisting sponge species that occupied the same general region and experienced overlapping environmental conditions.

Although host identity appears to be an important determinant of sponge microbiome structure, environmental conditions can still influence these associations. Sponge-associated microorganisms must tolerate changes in temperature, pH, nutrient availability, oxygen, salinity, and other environmental variables, and environmental stress can alter microbial community composition or activity [8]. Environmental change does not necessarily replace a host-specific microbiome. Instead, environmental stress may change the relative abundance or activity of existing microbial populations and activate different metabolic pathways within the holobiont [17]. This distinction provides an important framework for understanding sponge microbiomes: host identity may strongly influence the baseline structure of a microbial community, while environmental conditions can influence its functional state.

### 1.2 Sponge microbiomes and their biosynthetic potential

Marine sponges produce or associate with chemically diverse natural products. Researchers have described thousands of sponge-associated metabolites, including compounds with reported antimicrobial, antifungal, antiviral, anti-inflammatory, cytotoxic, antioxidant, enzyme-inhibitory, and antimalarial activities [18]. Although researchers historically attributed these metabolites primarily to sponge hosts, accumulating evidence indicates that sponge-associated microorganisms can contribute directly to their biosynthesis [19–24].

We can use metagenomic approaches to investigate this biosynthetic potential without cultivating microorganisms. Genome-resolved metagenomics allows us to identify microbial taxa and reconstruct portions of their genomes, while functional annotation can reveal genes and metabolic pathways associated with nutrient acquisition, stress tolerance, secondary metabolism, and host interactions [23–27]. We can further use biosynthetic gene cluster analyses to identify genomic regions that may contribute to secondary-metabolite production.

Because microbial community composition can differ substantially among sponge hosts, host-specific microbial associations may also produce differences in biosynthetic potential. By comparing the microbiomes of different sponge taxa that inhabit similar environments, we can investigate which microbial characteristics associate with host identity and which may associate more broadly with the surrounding environment.

### 1.3 Microbiome structure in sympatric sponges

In this study, we examined two sponge taxa, *Chondrilla* and *Chondrosia*, collected from the same shallow-water environment in the Florida Keys. These taxa represent distinct sponge lineages that often occupy overlapping marine habitats. Researchers have documented both genera in shallow reef-associated environments, and Caribbean sponge communities commonly contain multiple encrusting sponge taxa that occupy similar physical habitats [28,29,15]. Historical work from the western Bahamas also documented close ecological and morphological associations between *Chondrilla*-like and *Chondrosia*-like sponges, illustrating the difficulty of distinguishing these taxa based solely on external morphology [29]. More recent work has similarly examined *Chondrilla* and *Chondrosia* as coexisting sponge taxa within the same general marine environment [16].

Chondrilla caribensis is commonly found in shallow reef and mangrove environments in the Caribbean [28]. *C. caribensis* exhibits considerable ecological and morphological variation and can inhabit environments with fluctuating salinity, temperature, sediment exposure, and other physical conditions [28]. *Chondrosia* species have highly reduced or absent siliceous spicules and a firm, rubbery, or cartilaginous consistency [29,30].

The close environmental association of these taxa makes them useful for investigating host-associated microbiome structure. If the surrounding environment primarily determines microbiome composition, we would expect sponge specimens occupying the same habitat to share relatively similar microbial communities. In contrast, if host identity strongly determines microbial community structure, we would expect *Chondrilla* and *Chondrosia* to maintain distinct microbial assemblages despite experiencing the same local environmental conditions. Previous studies provide strong evidence for host-specific microbiomes in sponges, including among sympatric species [12–16].

Environmental conditions may nevertheless influence the functional state of sponge microbiomes. A host-specific microbial community may contain metabolic pathways that help the holobiont respond to environmental stress, and environmental changes may alter the activity or abundance of particular symbionts without eliminating the underlying host-associated community [8,17]. We therefore considered this distinction when examining the contrasting environmental responses that we observed between the two sponge taxa during freshwater exposure.

We aimed to characterize and compare the microbial communities associated with sympatric *Chondrilla* and *Chondrosia* specimens from the Florida Keys using shotgun metagenomic sequencing. Specifically, we aimed to: (1) characterize the microbial community composition associated with each sponge host; (2) compare the predicted functional and metabolic capabilities of their associated microbial communities; (3) identify genome-resolved microbial populations; (4) characterize the biosynthetic potential of the recovered microbial genomes; and (5) examine the microbiome results in the context of contrasting environmental responses observed during freshwater exposure.

We hypothesized that the two sponge taxa would harbor distinct microbial communities despite our collection of both taxa from the same general environment, consistent with previous evidence for host-specific sponge microbiomes. We further predicted that differences in microbial community composition would correspond to differences in predicted metabolic and stress-response functions.

## 2. Methods

### 2.1 Specimen collection and sequencing

We collected sponge specimens from a shallow, grassy habitat at Torch Key, Florida, at depths of less than 2 meters. The specimens occurred on rocky substrates within the shallow grass-associated habitat. We collected the *Chondrilla* and *Chondrosia* specimens from the same general collection area, where they experienced similar local environmental conditions.

For the freshwater exposure experiment, five black *Chondrosia* and five green *Chondrilla* specimens were collected in March 2023. For molecular analysis, three of the five *Chondrosia* specimens that survived from the 2023 collection were used, along with four additional green *Chondrilla* specimens collected in May 2024

We preserved approximately 1 cm³ of tissue from selected specimens in 95% ethanol for molecular analysis. We subsequently submitted three specimens of each host type to the Smithsonian National Museum of Natural History for molecular analysis and selected one *Chondrilla* specimen and one *Chondrosia* specimen for shotgun metagenomic sequencing.

#### Morphological analyses

We supported morphological identification by examining sponge skeleton and spicules. We cut approximately 0.5 cm³ of tissue from each specimen and submerged it in sodium hypochlorite solution to dissolve organic tissue and expose mineral spicules. After approximately 24 hours, we rinsed the samples three times with distilled water at approximately 10-minute intervals to remove residual bleach. For skeleton preparation, we followed the methodology described in Rutzler (1975) [32].

We allowed the resulting material to settle before examining it microscopically. We examined spicule morphology using light microscopy and scanning electron microscopy (SEM). We documented the presence, absence, and general morphology of siliceous spicules and compared these characteristics with published descriptions of *Chondrilla* and *Chondrosia* [28–30].

#### Metagenomic sequencing

We preserved approximately 1 cm³ of sponge tissue from the selected *Chondrilla* and *Chondrosia* specimens in 95% ethanol and submitted the samples to the Smithsonian Institution for DNA extraction and shotgun metagenomic sequencing.

We extracted DNA from a subsample of each specimen using the DNeasy Blood & Tissue Extraction Kit (Qiagen), following the manufacturer’s protocol. We prepared enzymatically sheared libraries targeting an insert size of approximately 400 bp using NEBNext Ultra II FS DNA Library Prep Kits (New England Biolabs). We amplified the libraries using ten PCR cycles and followed the kit manufacturer’s chemistry and thermocycler recommendations.

We used iTru y-yoke adapter stubs and iTru unique dual indices instead of NEB adapters and indices [33]. We quantified individual library sizes using a Qubit dsDNA HS assay (Thermo Fisher Scientific, Waltham, MA, USA) and High Sensitivity D1000 ScreenTape (Agilent, Santa Clara, CA, USA). We then pooled equimolar libraries and sequenced them on an Illumina NovaSeq platform using 150-bp paired-end reads.

### 2.2 Freshwater exposure experiment

We exposed sponge specimens to approximately 30% freshwater in a closed, non-recirculating aquarium system to characterize the contrasting environmental responses of *Chondrosia* and *Chondrilla*. The experiment included one saltwater control specimen of each taxon, which remained in seawater throughout the observation period. No filtration, feeding, continuous water exchange, or recirculation was used in the experimental system.

The initial experiment lasted one week, during which sponge condition and survival were monitored by observing visible tissue integrity, the development of necrosis, and signs of tissue degradation. At the end of this period, all green *Chondrilla* specimens had died. To further investigate the freshwater tolerance of *Chondrosia*, the surviving specimens were maintained in the same freshwater treatment for a total of 10 months without feeding. Their condition was assessed through continued observations of tissue integrity, necrosis, and degradation. At the end of this extended period, the surviving *Chondrosia* specimens were evaluated for pumping activity by introducing a green fluorescent dye, fluorescein, near the sponge tissue and observing whether the dye was transported through the aquiferous system and expelled through the oscula, indicating continued water-pumping activity.

### 2.4 Metagenomic assembly and genome reconstruction

We assessed sample quality with FastQC and removed adapter sequences with fastp (Ref: 10.1093/bioinformatics/bty560). We assembled quality-controlled paired-end reads independently for each sponge specimen using metaSPAdes v3.15.3 and excluded contigs shorter than 500 bp from downstream analyses.

We reconstructed metagenome-assembled genomes (MAGs) from assembled contigs using metagenomic binning performed on CONCOCT v1.1, MaxBin2 v2.2.4, and MetaBAT2 v1.7. We evaluated binning quality using completeness and contamination estimates with QUAST and used DAS Tool to integrate all genome bins. We annotated MAG taxonomy using GTDB-Tk. We annotated genes with Prokka v1.14.5 and predicted functions with eggNOG v2.1.9. We carried out all analyses on the KBase server.

Because sequencing depth, assembly size, and genome recovery differed substantially between the two specimens, we interpreted MAG-level comparisons primarily as evidence of microbial community structure and functional potential rather than as direct quantitative estimates of total microbial abundance.

### 2.5 Community-level taxonomic profiling

We used phyloFlash v3.4.2 to characterize microbial community composition based on recovered small-subunit ribosomal RNA sequences.

We used the resulting community profiles to compare the major microbial groups associated with the *Chondrilla* and *Chondrosia* specimens.

### 2.6 Sponge host phylogenetic analysis

Ribosomal and mitochondrial genes were recovered from the metagenomic data following the protocol described in Leal et al. (2017) [31]. We used BLASTn to align host ribosomal and mitochondrial sequences recovered from the metagenomic datasets with publicly available reference sequences in phylogenetic trees to evaluate the phylogenetic placement of the two sponge specimens. We aligned sponge-associated 18S rRNA and mitochondrial sequences recovered from the metagenomic datasets with sequences from other verongimorph sponges using MAFFT7 with the auto algorithm. We built a maximum likelihood tree using RAxML with rapid bootstrap (1000 iterations). Phylogenetic analyses were performed in Geneious. We then evaluated the taxonomic placement of the two specimens using these trees alongside morphological observations.

### 2.7 Functional annotation

We annotated recovered microbial genomes using Prokka and eggNOG-based functional annotation. We examined predicted proteins and metabolic functions for pathways associated with nutrient acquisition, environmental adaptation, stress response, secondary metabolism, pigment-associated functions, and sponge–microbe interactions.

### 2.8 Biosynthetic potential

We evaluated the biosynthetic potential of recovered microbial genomes using antiSMASH software for secondary-metabolism and biosynthetic-gene-cluster analyses. We examined predicted biosynthetic functions in the context of the microbial taxa from which we recovered them.

Because we could not reconstruct complete genomes from either sponge microbiome, we did not interpret the absence of a predicted biosynthetic pathway as evidence that the corresponding metabolite could not be produced by the holobiont.

## 3. Results

### 3.1 Morphological characterization of the sponge hosts

We collected 10 specimens of green and black morphology sponges at depths less than 2 meters in the Florida Keys (Figure 1A–B). Our microscopic and SEM examination of the green specimen revealed aster-type spicules (Figure 1C, 1E) consistent with the general spicule morphology reported for *Chondrilla caribensis* [28]. In contrast, the black specimen lacked detectable siliceous spicules under the examined conditions (Figure 1D, 1F). The specimen also exhibited a dark coloration and firm, rubbery or cartilaginous consistency characteristic of *Chondrosia*. These morphological observations supported assignment of the green specimen to *Chondrilla* and the black specimen to *Chondrosia*.

**Figure 1.**
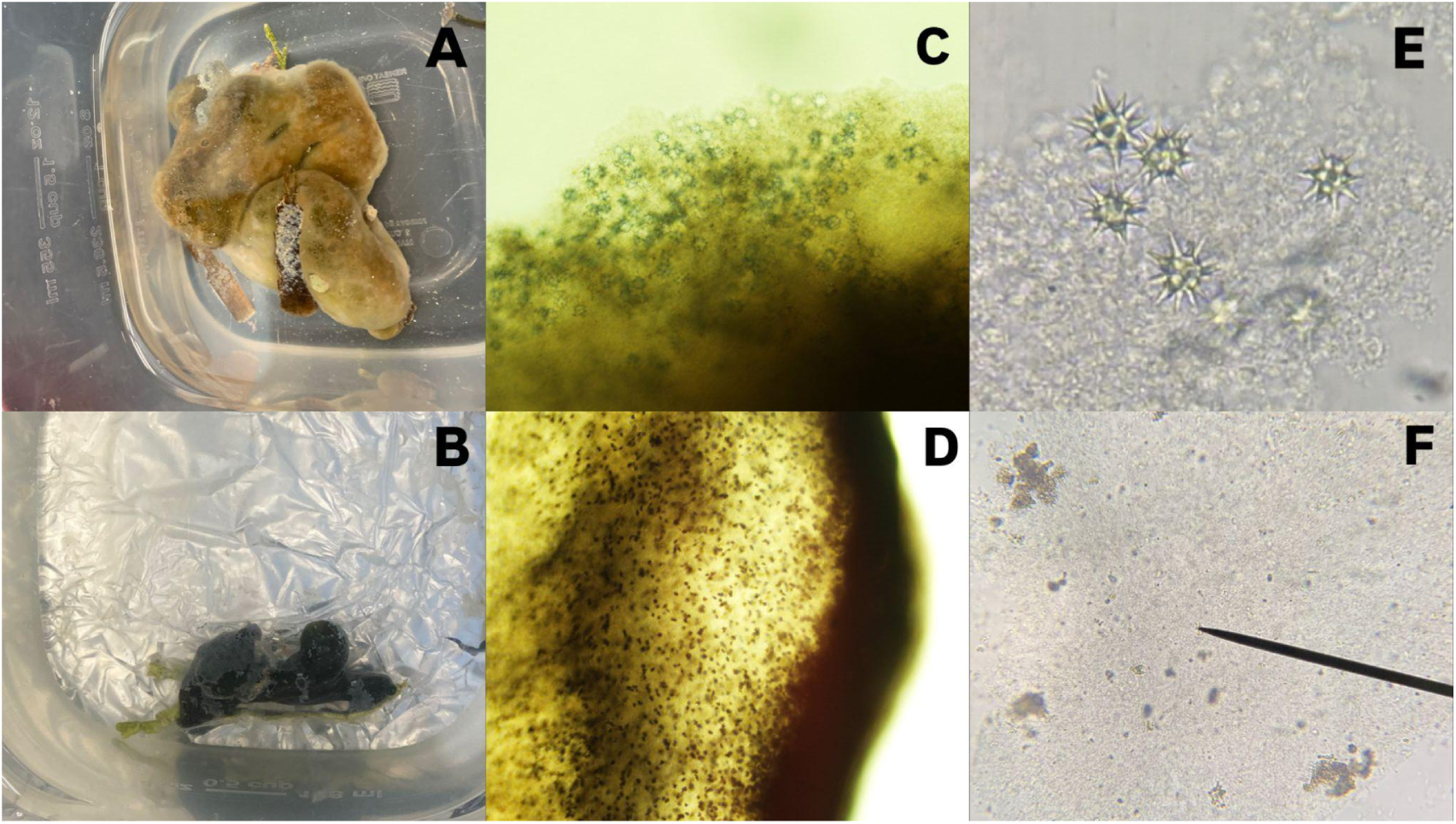
Representative images of the (A) *Chondrilla* and (B) *Chondrosia* specimens used in this study. (C and E) Microscopic and/or SEM images demonstrating the aster-type spicules present in *Chondrilla.* (D and F) Siliceous spicules were not detectable in *Chondrosia*.

### 3.2 Host phylogenetic placement

Our phylogenetic analysis agrees with our morphological observations, with the clades grouping *Chondrilla* and *Chondrosia* taxa receiving 100% branch support (Figure 3). The green specimen clustered with *Chondrilla*-associated reference sequences, supporting our identification of this specimen as *Chondrilla nucula*. In contrast, the black specimen clustered within *Chondrosia* rather than *Chondrilla*, supporting our assignment of this specimen to *Chondrosia sp*.

**Figure 2.**
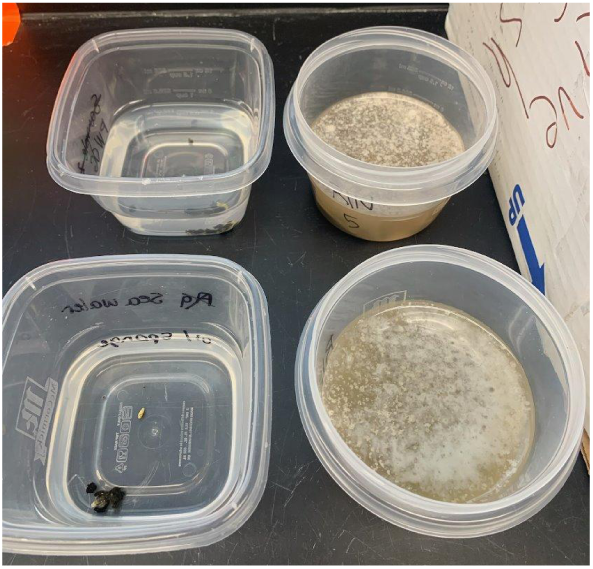
Condition of *Chondrosia (left)* and *Chondrilla (right)* specimens following exposure to 30% freshwater after 7 days.

**Figure 3.**
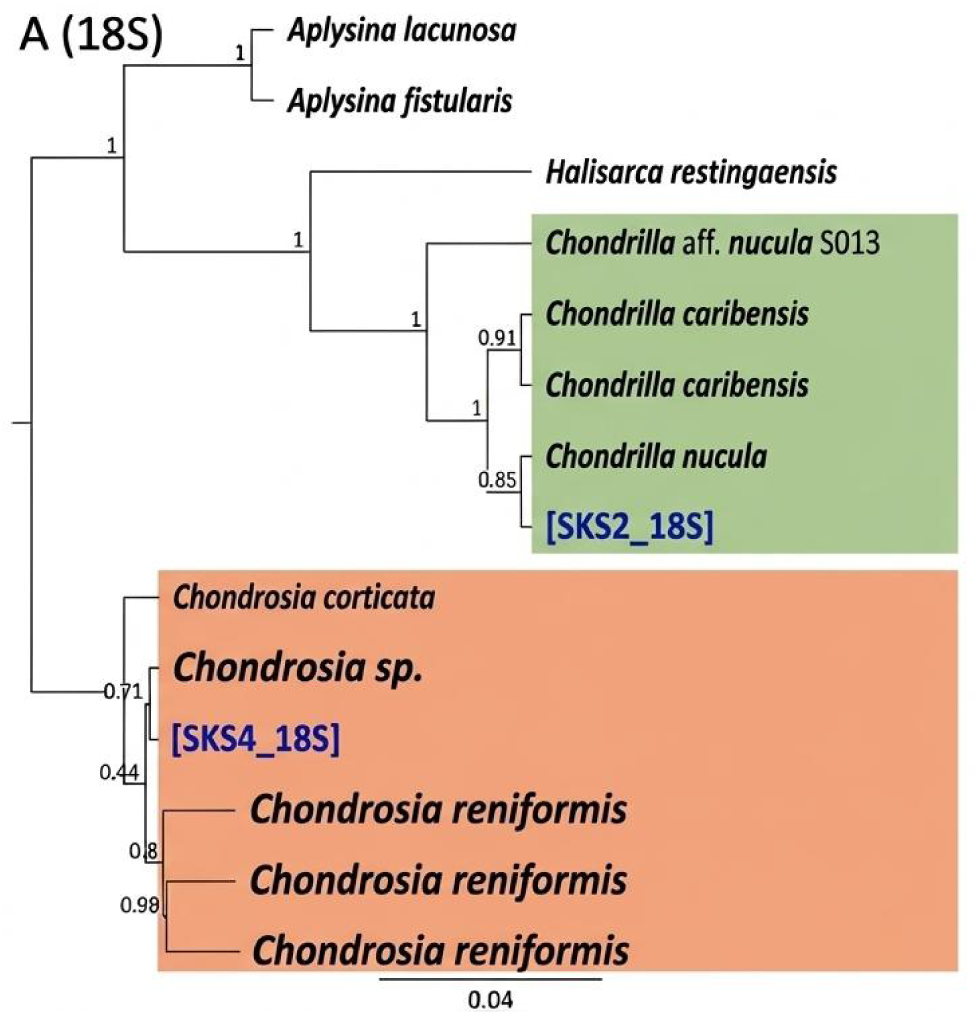
Bootstrap analysis of nuclear 18S sequences.

**Figure 3a.**
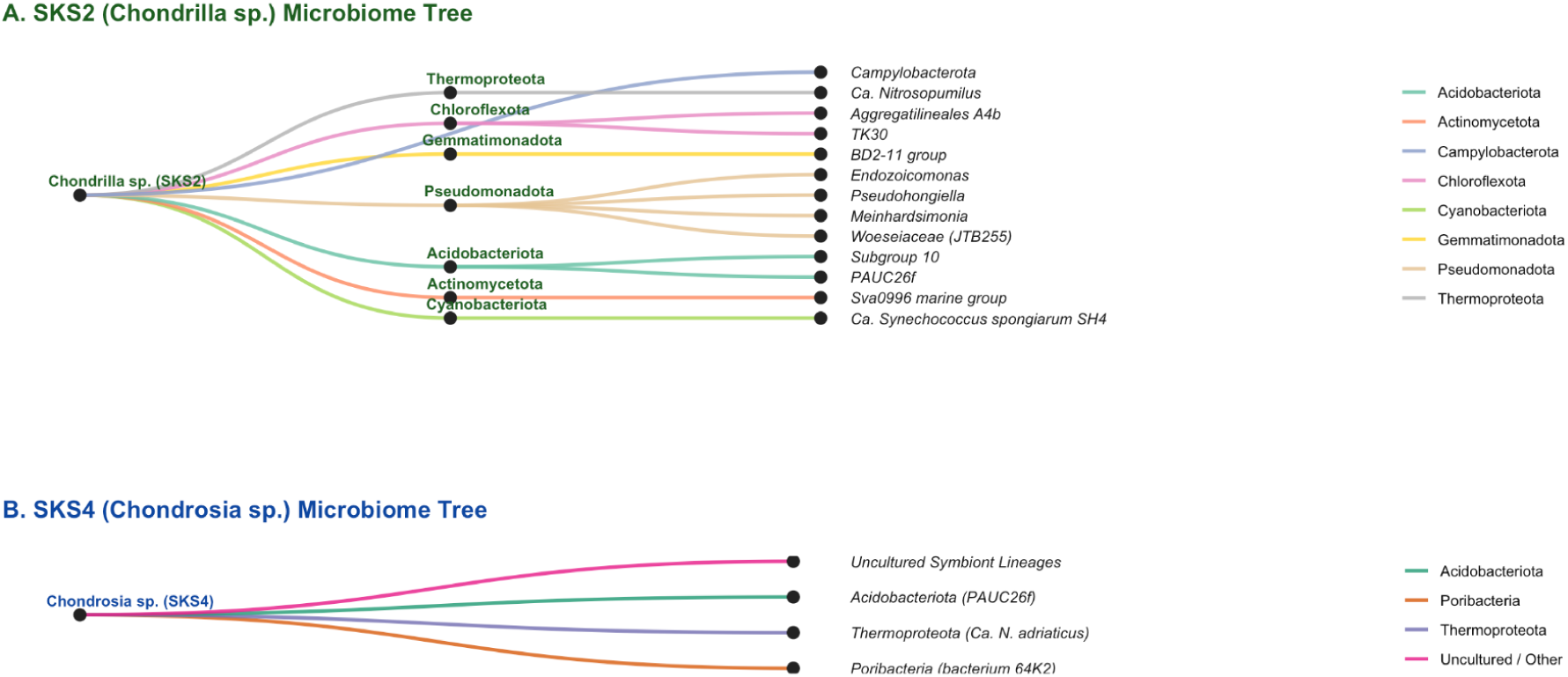
Taxonomic cladograms comparing the bacterial and archaeal community compositions of *Chondrilla* sp. (SKS2) (A) and *Chondrosia reniformis* (SKS4) (B) derived from SSU rRNA high-throughput sequencing datasets. Branches and nodes are color-coded by major phylum. Terminal node labels indicate dominant operational taxonomic units (OTUs) and uncultured symbiont lineages.

We do not interpret the observed mitochondrial relationships as definitive evidence of species-level differentiation within *Chondrosia*. Instead, our results support the placement of the black specimen within the genus *Chondrosia*. We would need additional reference sequences from geographically matched specimens to establish a more precise species-level identification.

**Table 1.**
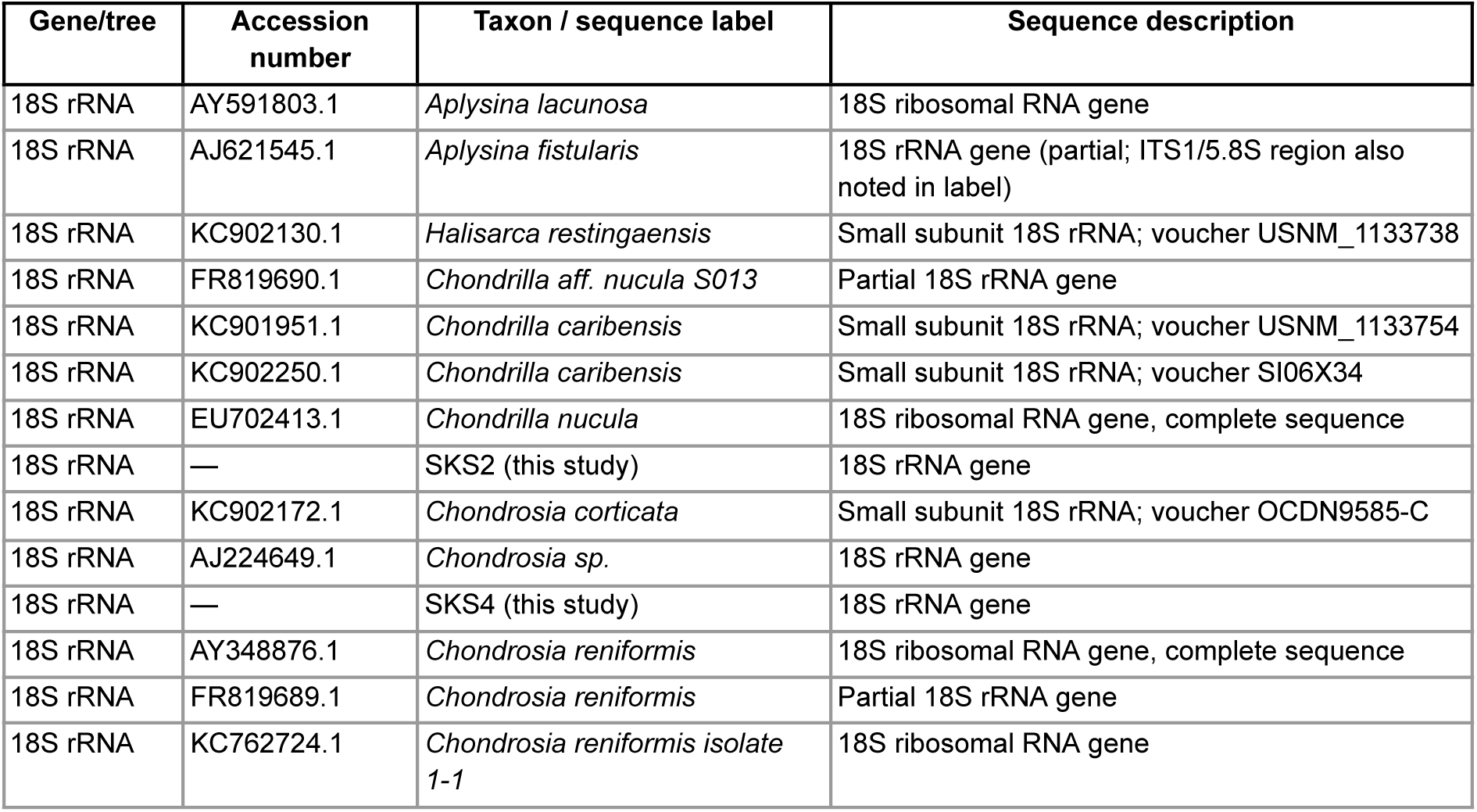
Accession numbers and sequence information for reference taxa used in the mitochondrial rrnL and nuclear 18S rRNA phylogenetic analyses of *Chondrilla* and *Chondrosia*. Sequences generated in this study are identified as SKS2 and SKS4.

| **Gene/tree** | **Accession number** | **Taxon / sequence label** | **Sequence description** |
|---|---|---|---|
| 18S rRNA | AY591803.1 | *Aplysina lacunosa* | 18S ribosomal RNA gene |
| 18S rRNA | AJ621545.1 | *Aplysina fistularis* | 18S rRNA gene (partial; ITS1/5.8S region also noted in label) |
| 18S rRNA | KC902130.1 | *Halisarca restingaensis* | Small subunit 18S rRNA; voucher USNM_1133738 |
| 18S rRNA | FR819690.1 | *Chondrilla aff. nucula S013* | Partial 18S rRNA gene |
| 18S rRNA | KC901951.1 | *Chondrilla caribensis* | Small subunit 18S rRNA; voucher USNM_1133754 |
| 18S rRNA | KC902250.1 | *Chondrilla caribensis* | Small subunit 18S rRNA; voucher SI06X34 |
| 18S rRNA | EU702413.1 | *Chondrilla nucula* | 18S ribosomal RNA gene, complete sequence |
| 18S rRNA | — | SKS2 (this study) | 18S rRNA gene |
| 18S rRNA | KC902172.1 | *Chondrosia corticata* | Small subunit 18S rRNA; voucher OCDN9585-C |
| 18S rRNA | AJ224649.1 | *Chondrosia sp.* | 18S rRNA gene |
| 18S rRNA | — | SKS4 (this study) | 18S rRNA gene |
| 18S rRNA | AY348876.1 | *Chondrosia reniformis* | 18S ribosomal RNA gene, complete sequence |
| 18S rRNA | FR819689.1 | *Chondrosia reniformis* | Partial 18S rRNA gene |
| 18S rRNA | KC762724.1 | *Chondrosia reniformis isolate 1-1* | 18S ribosomal RNA gene |

### 3.3 Contrasting responses to freshwater exposure

We observed markedly different responses to 30% freshwater exposure between the two sponge taxa. We used this experiment to characterize differences in tolerance to freshwater-associated osmotic stress and to provide physiological context for interpreting our metagenomic results.

The *Chondrosia* specimen remained viable under our experimental conditions for more than ten months in the closed, non-recirculating system. During this period, we observed that the specimen maintained overall tissue integrity without the extensive necrosis or tissue disintegration that we observed in the *Chondrilla* specimens. At the end of the period, we saw active pumping in the *Chondrosia* specimens when fluorescein was introduced.

In contrast, we observed rapid deterioration in the *Chondrilla* specimens following freshwater exposure, with complete tissue degradation occurring within several days.

### 3.4 Metagenomic sequencing and assembly

The *Chondrilla* specimen (SKS2) yielded 157,032 contigs with a total assembly length of 294,602,285 bp. We calculated an assembly N50 of 2,869 bp and an overall GC content of 48.92%. Our genome-binning analysis produced 37 candidate microbial bins.

The *Chondrosia* specimen (SKS4) yielded 75,223 contigs with a total assembly length of 71,190,216 bp. We calculated an assembly N50 of 923 bp and a GC content of 49.12%. We recovered three microbial bins from this dataset, with Bin003 estimated to be approximately 76% complete and 4.49% contaminated.

We recovered substantially more microbial genome bins from SKS2 than from SKS4, suggesting greater genome-resolved microbial diversity in the SKS2 dataset. However, because the two assemblies differed in sequencing depth and assembly characteristics, we cannot directly attribute this difference to greater overall microbial diversity in the *Chondrilla* microbiome.

### 3.5 Distinct microbial community composition

Our PhyloFlash analysis revealed distinct microbial community profiles between the *Chondrilla* and *Chondrosia* specimens.

In the SKS2 (*Chondrilla*) microbiome, we recovered a strong representation of Cyanobacteriota, including *Synechococcus spongiarum*. This group accounted for approximately 13.7% of the recovered SSU sequences in SKS2. We also detected Actinomycetota, Acidobacteriota, Pseudomonadota, and Thermoproteota (Nitrosopumilales).

In contrast, we found that the SKS4 (*Chondrosia*) microbiome contained a community characterized by Poribacteria, Thermoproteota (Nitrosopumilales), Acidobacteriota, and Pseudomonadota.

Together, our results demonstrate substantial differences in the microbial community profiles of the two sponge hosts, despite our collection of both specimens from the same general habitat. We observed a strong association with cyanobacteria in *Chondrilla*, whereas *Chondrosia* harbored a different assemblage characterized by Poribacteria and other sponge-associated microbial lineages.

### 3.6 Functional potential of the sponge microbiomes

Our functional annotation revealed differences in the predicted metabolic and physiological capabilities represented in the two metagenomic datasets.

We identified genes associated with fundamental microbial metabolism and sponge-associated functions in both microbiomes. However, the recovered microbial genomes differed in their representation of pathways associated with osmoregulation, secondary metabolism, pigment-associated functions, environmental stress responses, and sponge–microbe interactions.

We identified genes associated with oxidative stress protection, including superoxide dismutase and peroxiredoxin. We also detected DNA maintenance and repair functions, including MutS/MutL-associated mismatch repair and UvrABC-associated nucleotide excision repair. In addition, we identified protein stress-response functions involving DnaK and ClpB, as well as compatible-solute and osmotic-stress functions involving ectoine-associated pathways and trehalose transport.

These findings indicate that both microbiomes contain microorganisms with predicted capabilities that may support persistence within the chemically and physiologically demanding sponge environment. We also identified differences between the two datasets that suggest the host-associated microbial communities may vary in their potential to acquire nutrients, interact with their sponge hosts, and respond to environmental stress.

Because SKS2 and SKS4 differed substantially in assembly size and genome recovery, we focused our functional comparisons on the presence of functional categories rather than raw gene counts.

**Figure 4.**
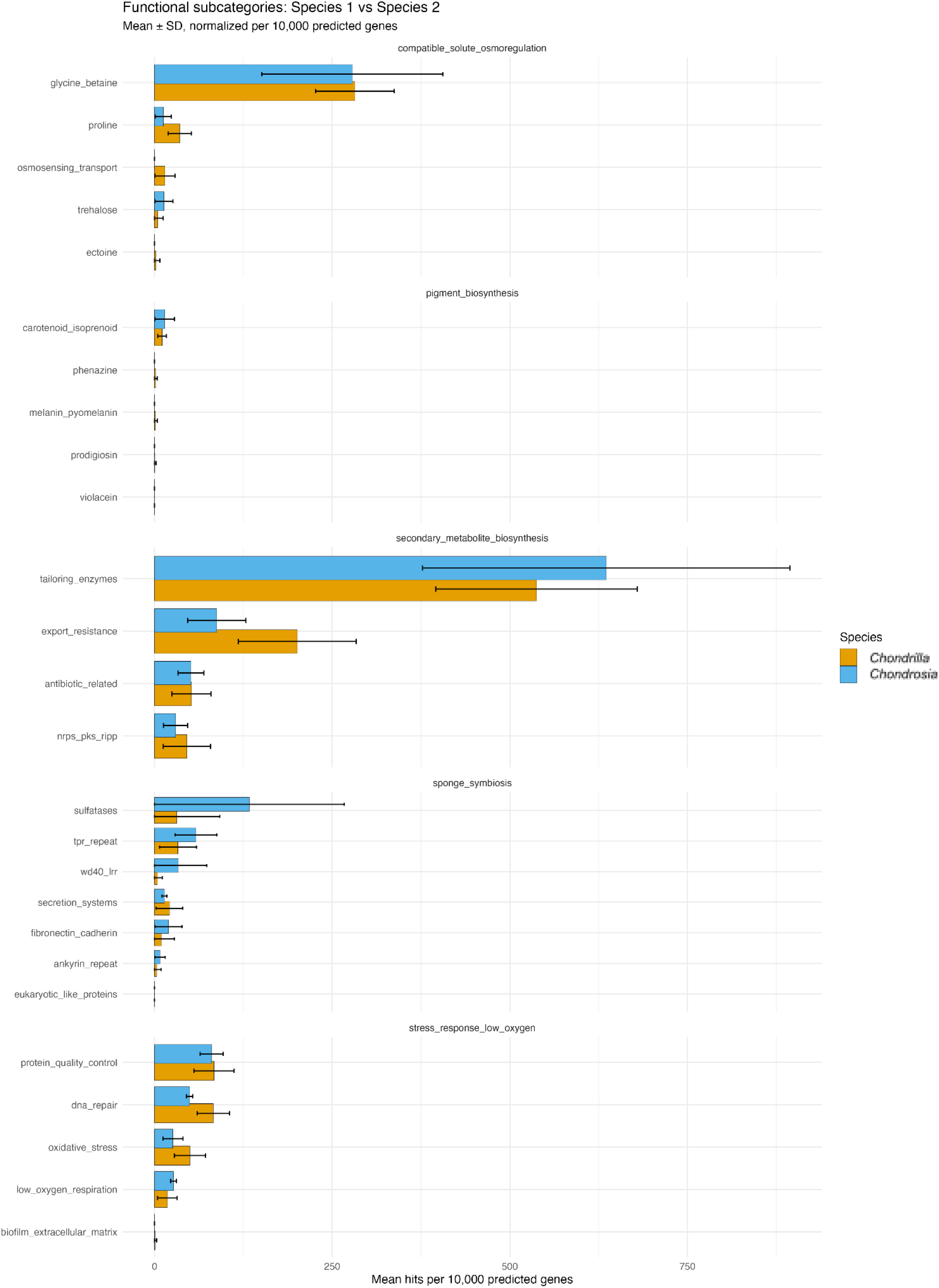
Comparison of predicted microbial functional subcategories between the black and green sponge morphs. Functional subcategories associated with compatible-solute osmoregulation, pigment biosynthesis, secondary-metabolite biosynthesis, sponge.

### 3.7 Biosynthetic potential

We identified predicted functions associated with secondary metabolism and biosynthetic processes in the recovered microbial genomes. These findings indicate that both sponge microbiomes contain microorganisms with potential metabolic capabilities that extend beyond basic cellular maintenance.

We could resolve different levels of biosynthetic diversity in the two datasets because assembly quality and MAG recovery differed between them. Therefore, we interpreted our biosynthetic results as evidence of genomic potential rather than direct evidence of metabolite production.

When we detected biosynthetic gene clusters, we treated their predicted products as hypotheses for future chemical and functional characterization rather than as confirmed metabolites.

**Figure 5.**
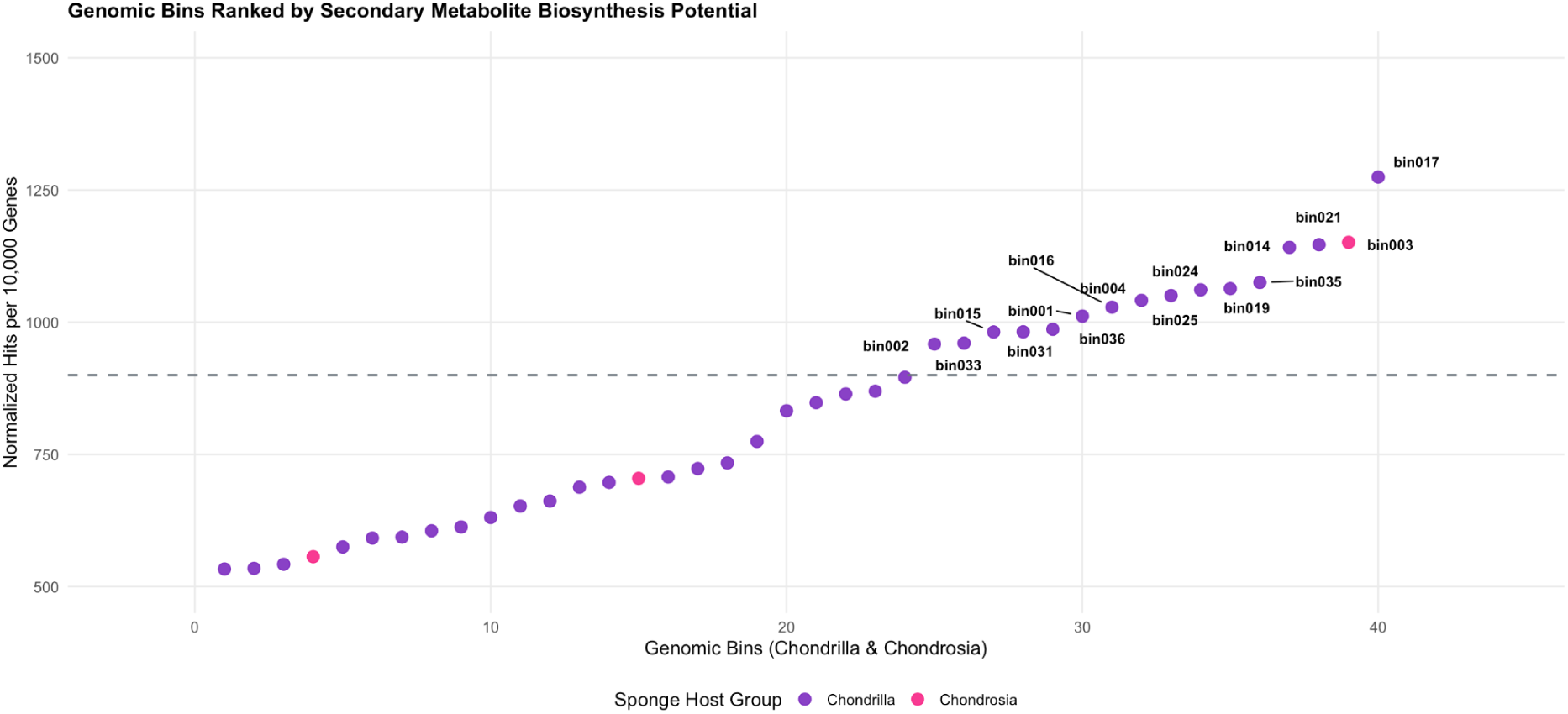
Relative abundance of predicted secondary-metabolite biosynthesis functions across recovered metagenome-assembled genomes. Values represent meanhits per 10,000 predicted genes.

**Figure 6.**
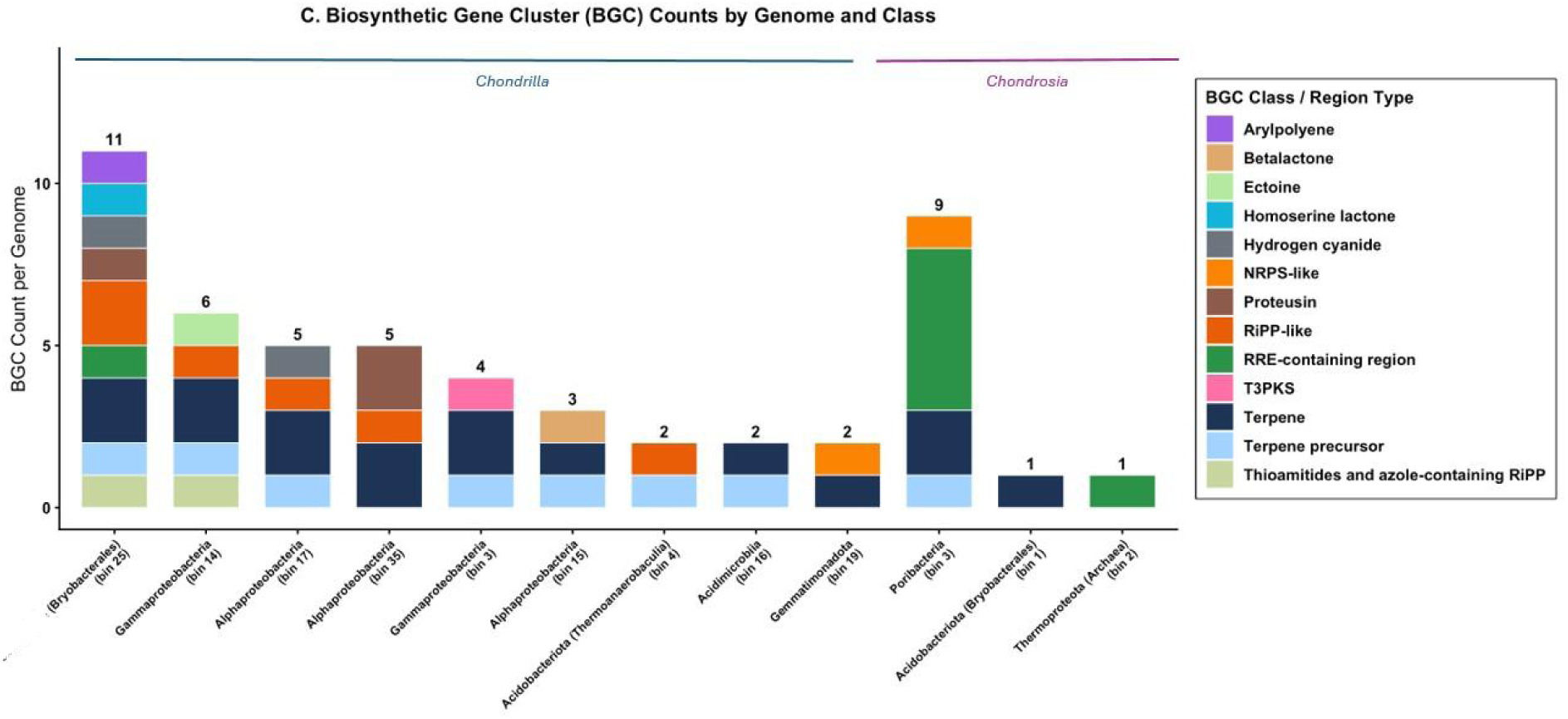
Biosynthetic gene cluster (BGC) counts by microbial genome and predicted class. Stacked bars show the number and predicted classes of biosynthetic gene clusters identified by antiSMASH in metagenome-assembled genomes (MAGs) recovered from *Chondrilla* and *Chondrosia* sponges. Each bar represents an individual MAG, labeled by its taxonomic assignment and bin number.

**Figure 7.**
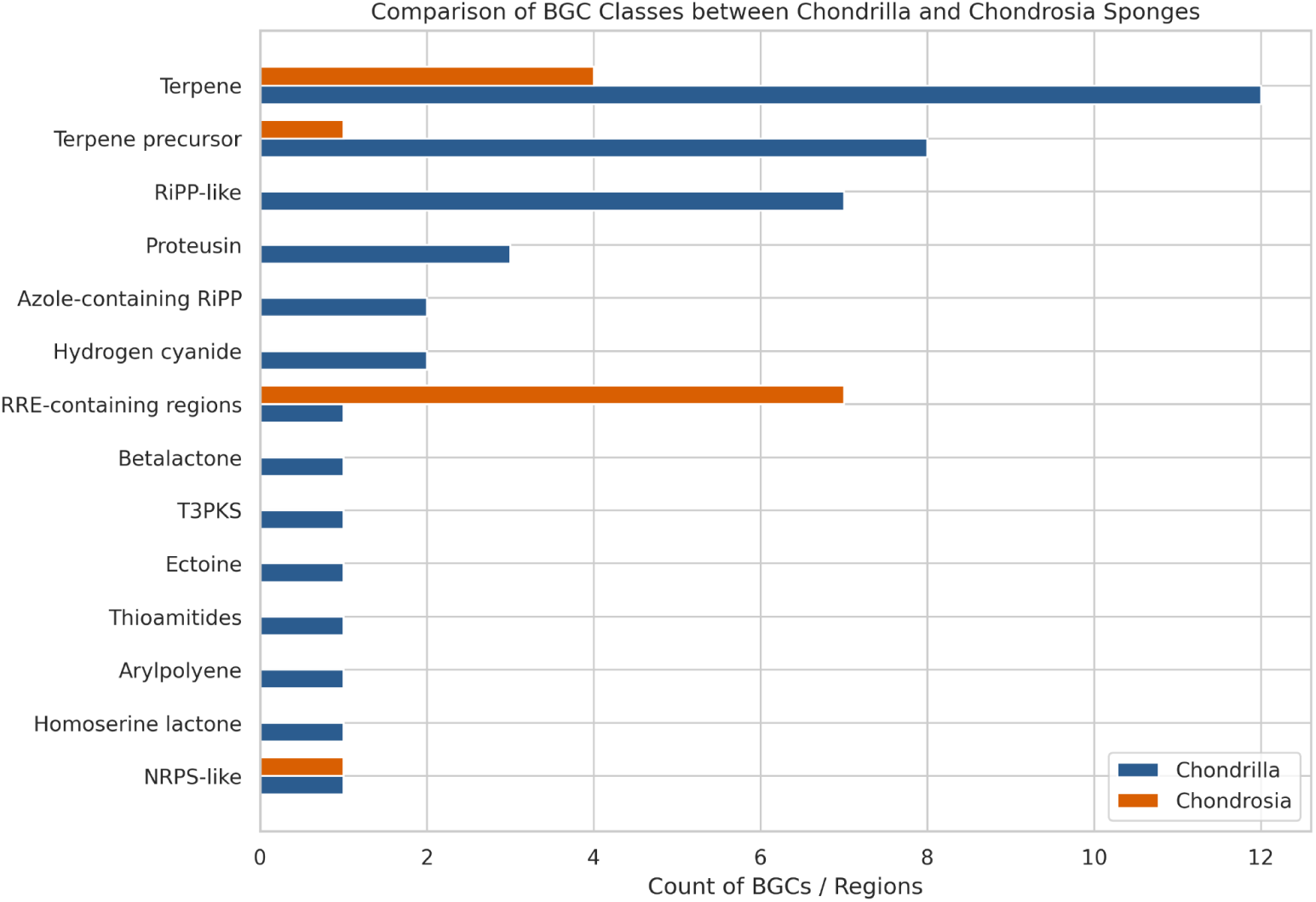
Comparative abundance of BGC classes between *Chondrilla* and *Chondrosia* sponge microbiomes. Horizontal bars represent the cumulative aggregate count of each biosynthetic class detected across all microbial bins derived from *Chondrilla* (blue) versus *Chondrosia* (orange) hosts.

## 4. Discussion

### 4.1 Taxonomic implications

Phylogenetic analyses of mitochondrial rrnL and nuclear 18S rRNA sequences placed SKS2 within the genus *Chondrilla* and SKS4 within *Chondrosia*. Although SKS4 clustered closely with *Chondrosia reniformis* in the rrnL tree, the 18S tree provided a less specific placement. This finding is particularly interesting because *C. reniformis* primarily occurs in the Mediterranean and eastern Atlantic, and researchers have questioned the accuracy of Caribbean specimens previously identified under this name, suggesting that they may represent a distinct taxonomic entity. These biogeographic and phylogenetic patterns raise the possibility that SKS4 represents a different *Chondrosia* species, potentially including an undescribed or cryptic lineage. However, the available data do not establish its species identity or confirm that it represents a new species. Further investigation using additional genetic markers, broader geographic sampling, and morphological comparisons could resolve its taxonomic status.

This taxonomic consideration is relevant to the microbiome results because host identity plays an important role in determining sponge-associated microbial community structure. Accurate host identification therefore strengthens the interpretation of microbiome differences between the two specimens.

### 4.2 Contrasting environmental responses in the context of microbiome differences

The freshwater experiment provides physiological context for the microbiome comparison. The *Chondrosia* specimen persisted for more than ten months under the static, low-salinity experimental conditions in a closed tank without aeration or feeding, whereas the *Chondrilla* specimen deteriorated within several days.

These observations demonstrate that the two host taxa differed in their tolerance to the experimental freshwater conditions. However, the present study cannot determine whether the sponge host itself, its microbial community, or interactions between the host and its associated microorganisms caused this difference.

The microbiome data provide a potential framework for investigating this question. The two hosts possessed substantially different microbial communities and differed in their predicted stress-related functions. The *Chondrilla* microbiome contained a strong representation of the photosynthetic cyanobacterium *Synechococcus spongiarum*, whereas the *Chondrosia* microbiome contained a different assemblage of sponge-associated microbial lineages, including *Poribacteria*. These differences could influence how each holobiont responds to changes in salinity or other environmental variables that could have prevented necrosis. At present, however, the study supports this relationship only as a hypothesis rather than a demonstrated mechanism.

### 4.3 Distinct microbiomes occur in sympatric *Chondrilla* and Chondrosia

The primary result of this study is that the *Chondrilla* and *Chondrosia* specimens harbored distinctly different microbial communities despite their collection from the same shallow-water environment. This finding is consistent with a large body of sponge microbiome research demonstrating that host identity can be a stronger determinant of microbiome composition than local environmental conditions [12–16].

The strong representation of *Synechococcus spongiarum* in the *Chondrilla* microbiome is particularly notable. Researchers have extensively documented photosynthetic symbionts in *Chondrilla*, and cyanobacteria can contribute carbon fixation and other metabolic functions to their sponge hosts [28]. The strong representation of *S. spongiarum* in *Chondrilla*, combined with its near absence from *Chondrosia*, therefore illustrates a host-associated microbial difference between two sponges occupying the same environment.

In contrast, *Chondrilla* contains a microbial assemblage characterized by Poribacteria, Chloroflexota, Nitrosopumilales, Acidobacteriota, and Pseudomonadota. Environmental exposure alone cannot easily explain the differences between these communities because researchers collected both specimens from the same general habitat. Instead, this pattern supports the established observation that sponge hosts selectively maintain distinct microbial communities.

This result agrees with studies demonstrating host-specific microbiomes across sponge species and geographic regions. Easson and Thacker [12] found that host identity maintained a strong effect on microbiome structure across tropical sponge taxa. Reveillaud et al. [13] demonstrated that sponge-specific bacterial associations persisted across substantial geographic and bathymetric gradients, while Schmitt et al. [14] identified species-specific bacterial communities alongside a smaller shared microbial core. In Caribbean sponges specifically, Freeman et al. [15] found that host identity explained a large proportion of microbiome community variation among sympatric species.

These results therefore provide additional metagenomic evidence that distinct sponge hosts can maintain distinct microbial communities while occupying overlapping environments.

### 4.4 Functional differences between the microbiomes

The predicted functional differences between the two sponge microbiomes provide a second level of distinction beyond taxonomic composition. The identified oxidative-stress response genes, DNA repair pathways, protein-folding and stress-response systems, and compatible-solute pathways suggest that the associated microorganisms possess the genetic machinery needed to tolerate conditions that can occur within sponge tissues.

The sponge mesohyl represents a chemically and physiologically heterogeneous environment. Microbial symbionts may encounter oxidative stress generated through host metabolism, fluctuating oxygen concentrations, osmotic changes, and antimicrobial compounds produced by the host or other symbionts [1,8].

The detection of functions associated with ectoine and trehalose metabolism is particularly relevant to osmotic regulation. Compatible solutes can stabilize cellular proteins and membranes under osmotic stress, providing a potential mechanism through which microbial symbionts tolerate changes in salinity. Similarly, DnaK- and ClpB-associated functions can contribute to protein homeostasis under cellular stress, while superoxide dismutase and peroxiredoxin provide mechanisms for managing reactive oxygen species.

These observations do not demonstrate that individual genes caused the contrasting physiological responses observed in the two sponge hosts. Rather, the identified functional characteristics provide hypotheses for future experiments linking microbial activity to sponge stress tolerance.

### 4.5 Biosynthetic potential of the associated microbiomes

After looking at the secondary-metabolism hits per 10,000 genes, bins with more than 900 hits were further examined using antiSMASH. However, not all bins exceeding this value produced identifiable BGC predictions. This suggests that a high abundance of secondary-metabolism-associated genes does not necessarily translate into recognizable biosynthetic clusters, highlighting the importance of using complementary approaches to assess microbial biosynthetic potential.

Across the 12 genomic bins, antiSMASH identified 51 BGCs, with bin25 (11 BGCs), associated with Acidobacteriota in *Chondrilla*, and bin3 (9 BGCs), associated with Poribacteria in *Chondrosia*, containing the highest numbers. Importantly, most of the predicted clusters did not match known products in reference databases. Similar research on sponge-associated bacteria has identified extensive BGC diversity, with relatively few clusters matching experimentally validated reference pathways [1]. These unidentified regions represent potential leads for future research, where their genetic organization and biosynthetic pathways could be investigated to determine what compounds they may produce.

Among the predicted BGC types, RRE-containing regions, RiPP-like clusters, terpenes, and terpene precursors were particularly notable. RREs (RiPP recognition elements) help biosynthetic enzymes recognize precursor peptides during RiPP production, making them useful markers for identifying potential peptide biosynthetic pathways [34]. RiPPs are of particular interest in drug discovery because members of this group have demonstrated antimicrobial activity and potential for therapeutic development [34]. Terpenes are also relevant because sponge-derived and sponge-associated terpenes have shown a wide range of biological activities, including anticancer, antibacterial, and anti-inflammatory effects [35]. A recent review documented 997 new terpene compounds reported from marine sponges and their associated organisms between 2009 and 2024 [35]. The presence of these BGC types in the analyzed genomes provides additional reason to investigate their biosynthetic pathways and potential products.

The potential importance of these findings is supported by the history of marine sponges in natural product discovery. Sponge-derived compounds have contributed to the development of medicines, including cytarabine and eribulin [35,36]. While some sponge-associated natural products are produced by microbial symbionts, others are synthesized by the sponge itself. This highlights the importance of investigating both the sponge and its associated microbial communities as sources of bioactive compounds. Therefore, characterizing these unstudied BGCs could provide opportunities to identify new biosynthetic pathways and potentially discover compounds with pharmaceutical applications.

### 4.6 Genome-resolved metagenomics provides functional insight but has important limitations

The metagenomic datasets differed considerably in assembly size and genome recovery. SKS2 contained substantially more contigs and yielded 37 candidate microbial bins, whereas SKS4 contained fewer contigs and yielded three bins. Differences in sequencing depth, community complexity, genome abundance, and assembly performance likely contributed to these results.

The greater number of recovered microbial genomes from SKS2 does not automatically indicate that *Chondrilla* possesses a more diverse microbiome than *Chondrosia*. Genome recovery depends on the relative abundance and genomic complexity of microorganisms in each sample, and low-abundance or highly heterogeneous populations may be difficult to reconstruct.

The community-level phyloFlash results complement MAG analysis by capturing microbial groups that may not have been sufficiently abundant or sufficiently well assembled to produce complete genome bins. Together, the two approaches provide a broader view of the microbial communities while demonstrating why researchers should interpret conclusions about absolute microbial diversity conservatively.

Future comparisons should include multiple biological replicates from each host species, standardized sequencing depth, and quantitative community profiling. These approaches would allow researchers to test host-specific microbial associations statistically rather than infer them from individual metagenomes.

### 4.7 Broader implications and future directions

The central finding of this study is that two sponge taxa occupying the same shallow-water environment can harbor markedly different microbial communities and functional potentials.

This pattern agrees with the broader literature demonstrating that sponge microbiomes are frequently structured by host identity rather than simply reflecting the surrounding environment [12–16].

The results also demonstrate the value of combining community-level profiling with genome-resolved metagenomics. Community profiling identified broad differences between the two microbiomes, while genome reconstruction and functional annotation generated hypotheses concerning the metabolic and stress-response capabilities of individual microbial populations.

Several limitations should guide future work. Most importantly, this study included only one sequenced specimen from each host taxon. Individual-level variation could therefore account for some of the observed differences. Researchers could test host effects statistically while controlling for environmental variation by collecting additional biological replicates from each species within the same habitat.

Researchers could use metatranscriptomics or metaproteomics to determine which predicted functions the microorganisms actively express under normal and stressful conditions. Finally, researchers could integrate metagenomics with metabolomics to test directly whether differences in microbial community composition and biosynthetic potential correspond to differences in sponge-associated chemistry.

These approaches could help distinguish three related processes: the establishment of host-specific microbial communities, the functional contributions of those communities to sponge physiology, and the capacity of the microbiome to respond to environmental stress.

Beyond these questions, the unusual survival observed in the *Chondrosia* specimens makes them particularly interesting for future research. Researchers could investigate how this sponge tolerated conditions that would be expected to stress many marine organisms and identify microbial pathways, secondary metabolites, or host mechanisms involved in stress tolerance, cellular maintenance, and survival. Further work integrating microbial genomics with metabolomics, sponge development, and cell biology could uncover the mechanisms underlying this response. Although researchers have not yet established the explanation, these specimens offer an intriguing starting point for investigating how sponge–microbe interactions may contribute to survival under challenging conditions. Future investigations may also explore whether the microbial pathways or secondary metabolites associated with these responses have biomedical relevance, particularly as potential sources of bioactive compounds with applications in biotechnology or drug discovery.

## 5. Conclusion

Our study demonstrates distinct microbial community compositions and predicted functional potential between sympatric Chondrilla and Chondrosia sponge hosts that we collected from the same shallow-water environment in the Florida Keys. We found a strong representation of Synechococcus spongiarum in Chondrilla and its near absence in Chondrosia. We also identified contrasting representations of Poribacteria and other microbial groups in Chondrosia. These findings support the broader observation that sponge microbiomes associate strongly with host identity.

We also identified differences in the predicted metabolic and stress-response capabilities of the two microbiomes, including functions associated with osmotic regulation, oxidative stress, DNA repair, protein stress, and secondary metabolism. These functional differences provide potential mechanisms that future studies can investigate to determine how sponge-associated microorganisms contribute to host physiology and environmental responses.

We further observed contrasting responses to freshwater exposure, demonstrating that Chondrilla and Chondrosia differ physiologically under osmotic stress. However, our study cannot establish whether their microbiomes directly mediate these differences. Instead, our combined findings on host-specific microbial communities, distinct functional potential, and contrasting environmental responses provide a framework for future experiments that test how sponge-associated microorganisms contribute to stress tolerance.

More broadly, our results support the use of sympatric sponge species as natural systems for investigating host-specific microbiome assembly and function. Because we collected both hosts under similar environmental conditions yet identified distinct microbial communities, we can use this comparison to investigate how host biology structures microbial associations and influences microbiome functional capacity. Future research that integrates microbial genomics, natural product discovery, and cell biology could further clarify how sponge–microbe interactions contribute to cellular maintenance and responses to environmental stress. Such research may also help us identify novel bioactive compounds and biological mechanisms with broader relevance to biomedical research.

## Acknowledgments

We are deeply grateful to the Louis Stokes Alliances for Minority Participation (LSAMP) program for supporting me as an undergraduate researcher and making this project possible. I would especially like to thank Dr. Allen Collins and Dr. Camille Leal for believing in this project and in us, and for generously supporting the metagenomic sequencing and processing of our samples. Their collaboration and guidance throughout this process were very important in making this work possible. We would also like to thank Dr. Joseph Ryan for welcoming this project into his lab, guiding us through the bioinformatics, and continually encouraging us to pursue our questions. We are grateful for his mentorship, and belief in our work. Finally, we extend our heartfelt thanks to everyone who helped us along the way, whether through conversations, meetings, Zoom calls, conferences, or simply taking the time to help us figure out where to go next. This project has been built through the generosity of people willing to share their knowledge, their time, and their belief in what we were trying to accomplish. We would not be here without you, and we are incredibly grateful to everyone who believed in these sponges as much as we did.

## Citations

1. Taylor, M. W., Radax, R., Steger, D., & Wagner, M. (2007). Sponge-associated microorganisms: Evolution, ecology, and biotechnological potential. Microbiology and Molecular Biology Reviews, 71(2), 295–347. 10.1128/MMBR.00040-06

2. Van Soest, R. W. M., Boury-Esnault, N., Vacelet, J., Dohrmann, M., Erpenbeck, D., De Voogd, N. J., Santodomingo, N., Vanhoorne, B., Kelly, M., & Hooper, J. N. A. (2012). Global diversity of sponges (Porifera). PLoS ONE, 7, e35105. 10.1371/journal.pone.0035105

3. Hentschel, U., Hopke, J., Horn, M., Friedrich, A. B., Wagner, M., Hacker, J., & Moore, B. S. (2002). Molecular evidence for a uniform microbial community in sponges from different oceans. Applied and Environmental Microbiology, 68, 4431–4440. 10.1128/AEM.68.9.4431-4440.2002

4. Webster, N. S., Wilson, K. J., Blackall, L. L., & Hill, R. T. (2001). Phylogenetic diversity of bacteria associated with the marine sponge *Rhopaloeides odorabile*. Applied and Environmental Microbiology, 67, 434–444. 10.1128/AEM.67.1.434-444.2001

5. Webster, N. S., Negri, A. P., Munro, M. M. H. G., & Battershill, C. N. (2004). Diverse microbial communities inhabit Antarctic sponges. Environmental Microbiology, 6, 288–300. 10.1111/j.1462-2920.2004.00570.x

6. Thomas, T., Rusch, D., DeMaere, M. Z., Yung, P. Y., Lewis, M., Halpern, A., Heidelberg, K. B., Egan, S., Steinberg, P. D., & Kjelleberg, S. (2010). Functional genomic signatures of sponge bacteria reveal unique and shared features of symbiosis. The ISME Journal, 4, 1557–1567. 10.1038/ismej.2010.74

7. Mohamed, N. M., Colman, A. S., Tal, Y., & Hill, R. T. (2008). Diversity and expression of nitrogen fixation genes in bacterial symbionts of marine sponges. Environmental Microbiology, 10, 2910–2921. 10.1111/j.1462-2920.2008.01704.x

8. Schmitt, S., Tsai, P., Bell, J., Fromont, J., Ilan, M., Lindquist, N., Perez, T., Rodrigo, A., Schupp, P. J., & Vacelet, J. (2012). Assessing the complex sponge microbiota: Core, variable and species-specific bacterial communities in marine sponges. The ISME Journal, 6, 564–576. 10.1038/ismej.2011.116

9. Grozdanov, L., & Hentschel, U. (2007). An environmental genomics perspective on the diversity and function of marine sponge-associated microbiota. Current Opinion in Microbiology, 10, 215–220. 10.1016/j.mib.2007.05.012

10. Hentschel, U., Piel, J., Degnan, S. M., & Taylor, M. W. (2012). Genomic insights into the marine sponge microbiome. Nature Reviews Microbiology, 10, 641–654. 10.1038/nrmicro2839

11. Wang, G. (2006). Diversity and biotechnological potential of the sponge-associated microbial consortia. Journal of Industrial Microbiology & Biotechnology, 33, 545–551. 10.1007/s10295-006-0123-2

12. Easson, C. G., & Thacker, R. W. (2014). Phylogenetic signal in the variation of brown sponge-associated bacterial communities. Microbial Ecology, 67(1), 217–227. 10.1007/s00248-013-0312-3

13. Reveillaud, J., Maignien, L., Eren, A. M., Huber, J. A., Apprill, A., Sogin, M. L., & Vanreusel, A. (2014). Host-specificity determines microbial community assembly in Mediterranean marine sponges. Environmental Microbiology, 16(7), 2122–2136. 10.1111/1462-2920.12396

14. Schmitt, S., et al. (2012). Core, variable and species-specific bacterial communities in marine sponges. The ISME Journal, 6, 564–576. 10.1038/ismej.2011.116

15. Freeman, C. J., et al. (2014). Specialized microbial consortia drive host specificity in sympatric Caribbean sponges. Marine Ecology Progress Series, 509, 145–158.

16. Mazzella, V., et al. (2020). Microbiome diversification among coexisting sponge species in shallow reef habitats. Microbial Genomics, 6(11), e000455.

17. Luter, H. M., et al. (2012). Environmental stress and microbiome dynamics in marine holobionts. Frontiers in Microbiology, 3, 366.

18. Hong, L.-L., Ding, Y.-F., Zhang, W., et al. (2022). Chemical and biological diversity of new natural products from marine sponges: A review (2009–2018). Marine Life Science & Technology, 4, 356–372. 10.1007/s42995-022-00132-3

19. Paul, V. J., Arthur, K. E., Ritson-Williams, R., Ross, C., & Sharp, K. (2007). Chemical defenses: From compounds to communities. Biological Bulletin, 213, 226–251. 10.2307/25066642

20. Haygood, M. G., Schmidt, E. W., Davidson, S. K., & Faulkner, D. J. (1999). Microbial symbionts of marine invertebrates: Opportunities for microbial biotechnology. Journal of Molecular Microbiology and Biotechnology, 1, 33–43.

21. Thomas, T. R. A., Kavlekar, D. P., & LokaBharathi, P. A. (2010). Marine drugs from sponge-microbe association—A review. Marine Drugs, 8, 1417–1468. 10.3390/md8041417

22. Mehbub, M. F., Lei, J., Franco, C., & Zhang, W. (2014). Marine sponge derived natural products between 2001 and 2010: Trends and opportunities for discovery of bioactives. Marine Drugs, 12, 4539–4577. 10.3390/md12084539

23. Waters, A. L., Peraud, O., Kasanah, N., Sims, J. W., Kothalawala, N., Anderson, M. A., et al. (2014). An analysis of the sponge *Acanthostrongylophora ingens*’ microbiome yields an actinomycete that produces the natural product manzamine A. Frontiers in Marine Science, 1, 54. 10.3389/fmars.2014.00054

24. Wakimoto, T., Egami, Y., Nakashima, Y., et al. (2014). Calyculin biogenesis from a pyrophosphate protoxin produced by a sponge symbiont. Nature Chemical Biology, 10, 648–655. 10.1038/nchembio.1573

25. Schirmer, A., Gadkari, R., Reeves, C. D., Ibrahim, F., DeLong, E. F., & Hutchinson, C. R. (2005). Metagenomic analysis reveals diverse polyketide synthase gene clusters in microorganisms associated with the marine sponge *Discodermia dissoluta*. Applied and Environmental Microbiology, 71, 4840–4849. 10.1128/AEM.71.8.4840-4849.2005

26. Kim, T. K., & Fuerst, J. A. (2006). Diversity of polyketide synthase genes from bacteria associated with the marine sponge *Pseudoceratina clavata*: Culture-dependent and culture-independent approaches. Environmental Microbiology, 8, 1460–1470. 10.1111/j.1462-2920.2006.01040.x

27. Pimentel-Elardo, S. M., Grozdanov, L., Proksch, S., & Hentschel, U. (2012). Diversity of nonribosomal peptide synthetase genes in the microbial metagenomes of marine sponges. Marine Drugs, 10, 1192–1202. 10.3390/md10061192

28. Rützler, K., Piantoni, C., van Soest, R. W. M., & Díaz, M. C. (2007). *Chondrilla caribensis* and related species: morphology, coloration, spicules, and habitat. Marine Ecology. 10.1111/j.1439-0485.2007.00183.x

29. de Laubenfels, M. W. (1949). The Sponges of the Western Bahamas. American Museum Novitates. https://www.aoml.noaa.gov/general/lib/CREWS/Cleo/Exuma/RG_exu23.pdf

30. Lazoski, C., Solé-Cava, A. M., Boury-Esnault, N., Klautau, M., & Russo, C. A. M. (2001). Cryptic speciation in a high gene flow scenario in the oviparous marine sponge *Chondrosia reniformis*. Marine Biology, 139, 421–429. 10.1007/s002270100542

31. Glenn, T. C., et al. (2019). Adapter designs, workflows, and protocols for cost-effective and high-throughput targeted sequencing (iTru protocol). Methods in Ecology and Evolution, 10(10), 1774–1785.

32. Li, H., Ding, W., & Zhang, Q. (2024). Discovery and engineering of ribosomally synthesized and post-translationally modified peptide (RiPP) natural products. RSC Chemical Biology, 5, 90–108. 10.1039/D3CB00172E

33. Yuan, Y., et al. (2025). Bioactive Terpenes from Marine Sponges and Their Associated Organisms. Marine Drugs, 23(3), 96. 10.3390/md23030096

34. Newman, D. J., & Cragg, G. M. (2012). Natural Products as Sources of New Drugs over the 30 Years from 1981 to 2010. Journal of Natural Products, 75, 311–335. 10.1021/np200906s

